# Coupling between the cell wall and bacterial membrane alters small molecule transport

**DOI:** 10.64898/2026.12.11.773344

**Authors:** Kyra L. Pulver, Sadhana Bhat, Victoria Lisena, Allison L. Wellander, Tessa R. Calhoun

**Affiliations:** Chemistry, University of Tennessee, Knoxville, 1420 Circle Dr, Knoxville, 37996, TN, USA; Biochemistry and Molecular Biology, University of Tennessee, Knoxville, 1311 Cumberland Avenue, Knoxville, 37916, TN, USA; Chemical and Biomolecular Engineering, University of Tennessee, Knoxville, 1512 Middle Drive, Knoxville, 37996, TN, USA

**Keywords:** Bacterial cell wall, membrane lipid organization, membrane permeability, second harmonic scattering

## Abstract

The bacterial cell wall is classically viewed as a static, protective barrier, but emerging evidence suggests it also actively shapes lateral organization of the underlying plasma membrane. Here, we test the functional implications of wall-membrane coupling in the simple, model bacterium, *Staphylococcus aureus*. Using second harmonic scattering to track small-molecule transport in real time, we show that transport is slowed in protoplasts lacking a cell wall when compared to intact cells. This result stands in contrast to the expectation that the cell wall acts solely as a diffusion barrier. This effect persists after ATP depletion and is accompanied by a reduction in lateral membrane heterogeneity, visualized by homogenization of punctate lipid staining upon wall removal. These results indicate that the cell wall maintains lipid domain boundaries that can facilitate, rather than impede, passive membrane permeation, revealing a structural route by which the wall could govern antibiotic access to the membrane.

## Introduction

Although bacterial physiology emerges from the interplay between the cytoplasmic membrane and the cell wall, these two envelope components have traditionally been studied in relative isolation. The membrane, in particular, has long been described as a fluid mosaic in which lipids and proteins mix freely and uniformly.[1, 2] It is now understood that biological membranes are far more organized with lipids and proteins sorted into distinct regions, or domains, that concentrate particular functions into specific areas of the membrane surface.[2–9] In bacteria, this lateral organization is not merely a structural curiosity but is directly tied to survival and pathogenicity.[5–11]

A central and unresolved question is what maintains the lateral membrane organization. While previous work has supported the role of membrane proteins [6, 7, 12] and lipid composition, [5, 10, 13] an alternative contributor, supported by a growing body of evidence, is the cell wall itself. The bacterial cell wall is a rigid, mesh-like structure of peptidoglycan that surrounds the cytoplasmic membrane and gives bacteria their shape. Conventionally viewed as a passive structural shell, the wall is increasingly recognized as an active participant in membrane organization. [11, 14–16]

While previous work has demonstrated links between the cell wall and membrane-associated protein activity, the possibility that wall-induced organization also governs the membrane’s functional biophysical properties has not been tested. Prior studies have used fluorescence microscopy to visualize how membrane components are spatially distributed, [6, 15, 17, 18] but these approaches reveal where components are, with functional consequences linked solely to protein activity as opposed to membrane biophysics. One well-established functional consequence of lipid domain structure is its effect on membrane permeability. When a membrane contains coexisting lipid phases, the boundaries between those phases are sites of imperfect molecular packing, and small molecules cross the membrane preferentially at these boundaries.[19] Modern theoretical and experimental studies converge on this same conclusion, showing that roughly 90% of small-molecule crossing events occur at phase boundaries and that boundary regions substantially assist permeation relative to either phase alone.[20–22] These findings lead to a counterintuitive but testable prediction: if the cell wall maintains membrane domains, then removing the wall should erase the boundaries between phases, and the membrane should paradoxically become less permeable to small molecules, even though the wall is often pictured simply as a rigid outer barrier.

Here we report experiments designed to test this prediction in living *Staphylococcus aureus* cells. We used second harmonic scattering (SHS) spectroscopy, a second order nonlinear optical technique, to monitor a small dye molecule crossing the membranes of intact *S. aureus* cells and their corresponding protoplasts in which the cell wall has been enzymatically removed. Measuring passive permeation in living bacteria remains difficult as established approaches to transmembrane transport report either accumulated probe or channel conductance, and most require lysis, labeling, or reconstituted vesicles.[23, 24] Because SHS detects molecules specifically at the membrane surface rather than in the surrounding solution, it resolves both adsorption and translocation of an unmodified probe in real time, in living cells, and without genetic engineering or fluorescent labeling.[25–31] We find that protoplasts transport the small molecule, malachite green, more slowly than intact cells, matching the prediction that removing the wall eliminates phase boundaries. This slowdown does not depend on active cellular transport processes, since it persists after treating cells with arsenate to deplete their energy supply, and it is not explained by any change in the overall amount of cardiolipin in the membrane. Fluorescence microscopy independently confirms that protoplasts have a noticeably more uniform lipid distribution than intact cells. Together, these results provide the first direct functional evidence that the *S. aureus* cell wall maintains lateral organization within the membrane, and that this organization facilitates the passive movement of small molecules across it through a phase boundary mechanism. These findings reveal a coupling between the cell wall and the membrane with functional consequences for antibiotic uptake.

## Results

### Cellular wall removal reduces envelope thickness

The cellular envelope of *S. aureus* consists of a thick peptidoglycan cell wall that encapsulates the cytoplasmic membrane.[32– 34] This wall is a crosslinked mesh of glycan strands interspersed with wall teichoic acids which are anionic polymers that extend through the peptidoglycan layer and contribute to its surface charge and permeability.[35] Removing the wall, and its covalently attached teichoic acids,[36] yields a ‘protoplast’ with an exposed membrane that we can use to assess the influence of peptidoglycan on membrane dynamics. While osmotically fragile, requiring an isotonic buffer, the protoplasts are metabolically active.[37] Before measuring the membrane properties of the protoplasts, we confirmed the removal of the cell wall using both Gram staining and transmission electron microscopy (TEM) as shown in Fig. 1. The top row shows brightfield images of Gram-stained intact *S. aureus* cells (a) and their corresponding protoplasts (b). The loss of the thick peptidoglycan wall in the protoplasts prevents the retention of the crystal violet dye leading to the observed color difference.[38] Further confirmation of wall removal can be seen in the Fig. 1 TEM images of the *S. aureus* cells (c,e) and their corresponding protoplasts (d,f) after fixation with glutaraldehyde. The surface of the intact cells (Fig. 1c,e) is characterized by the thick wall, which measures ∼26 nm, comparable to previous cryo-EM measurements.[39] In contrast, the protoplasts are only bound by a thin (∼ 8 nm) boundary consistent with the plasma membrane (Fig. 1d,f), confirming the presence of an exposed membrane for subsequent study.

**Fig. 1.**
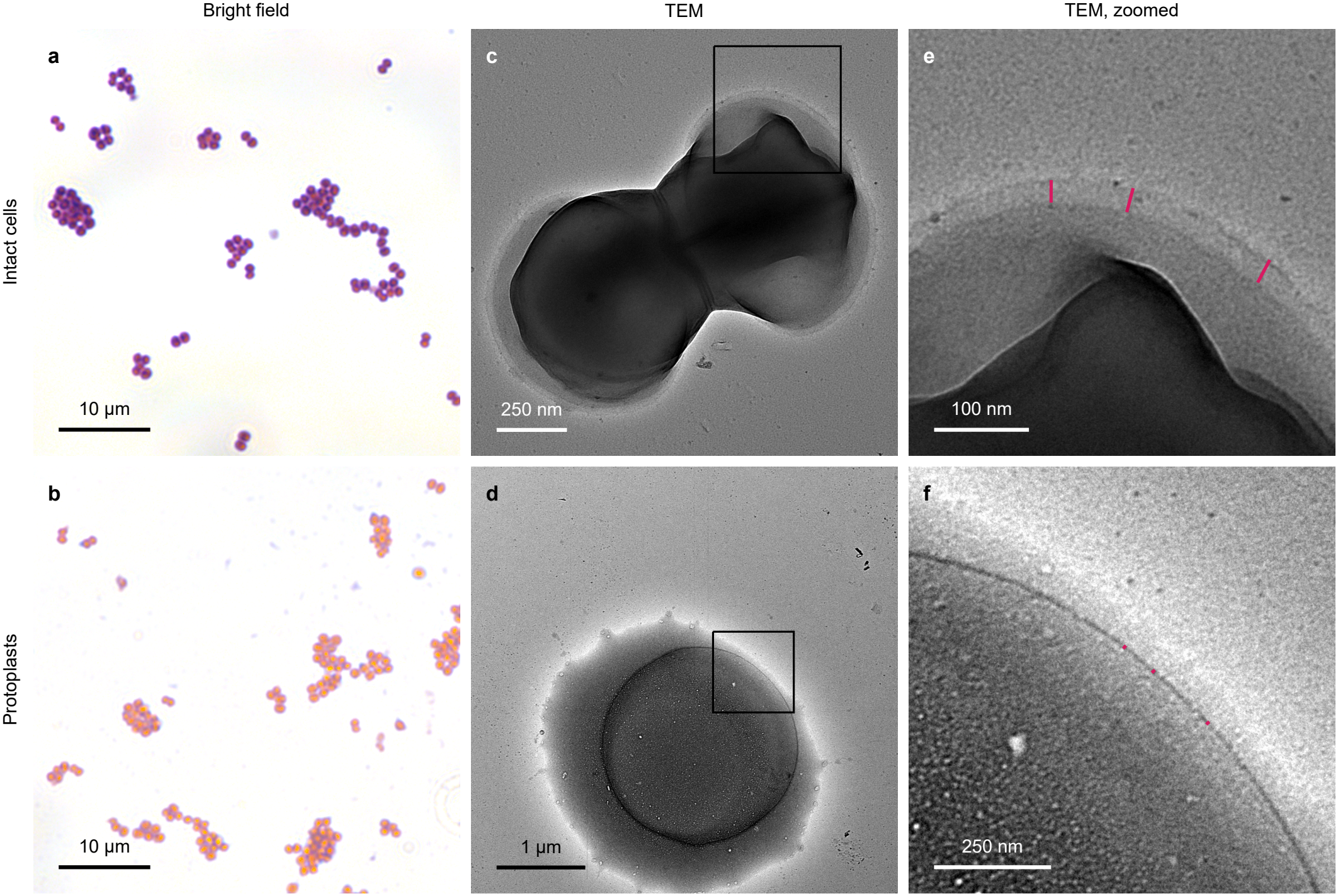
Cell wall removal thins the cellular envelope. Brightfield images of Gram-stained intact cells (**a**) and protoplasts (**b**). **c-f** Transmission electron microscopy (TEM) images of intact cells (**c,e**) and protoplasts (**d,f**); boxes in **c** and **d** mark the regions enlarged in **e** and **f.** Pink lines indicate three representative measurement positions, yielding a measured envelope of ∼ 26 nm in intact cells (measured from *n* = 11 segments along one cell) and ∼ 8 nm in protoplasts (measured from *n* = 10 segments along one cell).

### Cell wall removal does not alter bulk lipid ordering

Having confirmed that protoplasts lack a cell wall, we next asked whether the process of wall removal itself perturbs the membrane in ways that could confound later measurements of membrane behavior. Previous work has shown that during the process of wall removal, cells can acclimate by increasing the concentration of cardiolipin in the membrane.[40] To mitigate this confounding factor, enzymatic digestion of the wall was performed at 0°C to suppress changes in lipid composition.[41] We measured the cardiolipin content in both the intact cells and protoplasts, as shown in Fig. 2a, and found no significant difference between the samples. The previously observed lipid remodeling upon protoplast formation was also noted to cause changes in lipid fluidity.[40] To further ensure our protoplast preparation did not induce such changes, we performed additional fluorescence assays with laurdan and diphenylhexatriene (DPH).

**Fig. 2.**
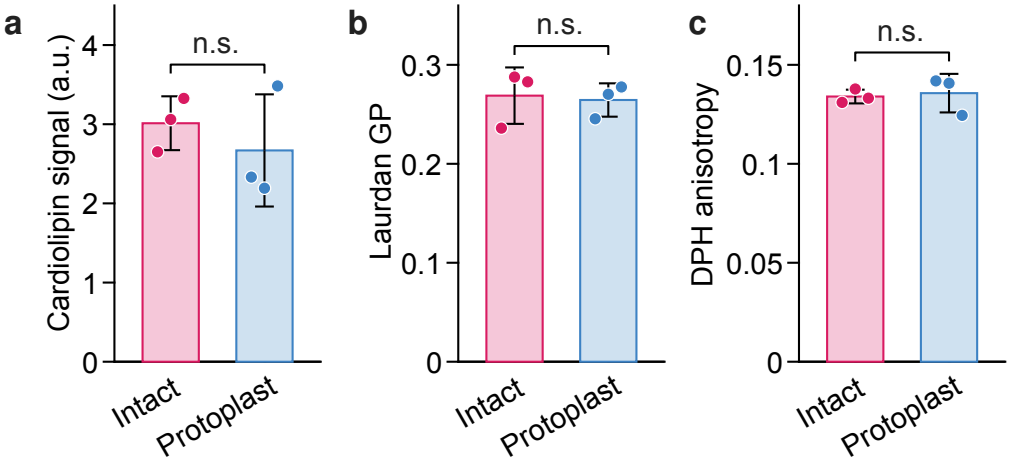
Bulk membrane order and cardiolipin composition are unchanged by cell wall removal. Steady-state fluorescence measurements of **a** cardiolipin content, **b** laurdan generalized polarization (GP) and **c** DPH anisotropy. Bars show the mean, error bars the s.d., and points the individual biologically independent cultures (*n* = 3 per condition). Statistical significance was assessed by Welch’s *t*-test (*p >* 0.2 for all comparisons; n.s., not significant.)

Laurdan is a commonly used fluorescent dye for visualizing biological membranes and exhibits a shift in its emission spectrum depending on the polarity of its immediate environment.[42] In a membrane, polarity changes arise from water penetration, and this shift can be quantified by calculating the GP value to assess the membrane order.[42, 43] The laurdan GP values for intact cells and protoplasts are presented in Fig. 2b. Both values are consistent with our previous laurdan measurements on intact *S. aureus* cells,[44] and no significant difference is observed when the cell wall of the bacteria is removed.

We complement this measurement with a fluorescence anisotropy study of DPH. This nonpolar molecule embeds into the hydrophobic region of the membrane where its orientation and rotational freedom can be quantified to report on lipid ordering deeper in the membrane than laurdan.[45, 46] As can be seen in Fig. 2c, the DPH anisotropy values that we measure for both intact cells and protoplasts agree with values from studies on other Gram-positive protoplasts[47] and again show no significant difference arising from the presence of the cell wall, supporting our laurdan measurements. It should be noted that our reported DPH anisotropy values are higher here than in our previous report.[44] The higher value we measured here corresponds to a more ordered membrane environment, which likely arises from the high sucrose content of the media necessary to maintain isotonic conditions for stable protoplasts.[48, 49] Together, these bulk measurements indicate that wall removal does not introduce confounding changes to overall lipid order or composition.

### Cell wall removal reduces lateral membrane heterogeneity

Bulk measurements of lipid order describe the membrane as a whole, but they cannot detect whether lipids are organized into smaller, spatially distinct regions. Membrane domains are functional regions formed by the lateral segregation of ordered and disordered lipids and are bounded by interfaces of perturbed lipid packing.[3, 9, 19, 22] To determine whether the cell wall influences this lateral organization, we turned to the membrane probe DiIC12, which, unlike laurdan and DPH, demonstrates a specific binding affinity for regions of the membrane with increased fluidity and therefore reports on membrane domain organization rather than global order.[15, 50, 51]

Figure 3a shows DiIC12 staining on intact cells where clear puncta are visible, indicating discrete fluid regions within the membrane. In contrast, the protoplast images in Fig. 3b show a more homogeneous distribution of DiIC12. The heterogeneity of the image arising from the puncta was quantified as the coefficient of variation (CV) of DiIC12 intensity within each cell.[52–54] The median CV fell from 0.36 in intact cells to 0.28 in protoplasts (Fig. 3c). This 23% decrease shows that the membrane fluid regions were disturbed by the loss of the peptidoglycan implicating a role for the wall in maintaining spatial membrane heterogeneity.

**Fig. 3.**
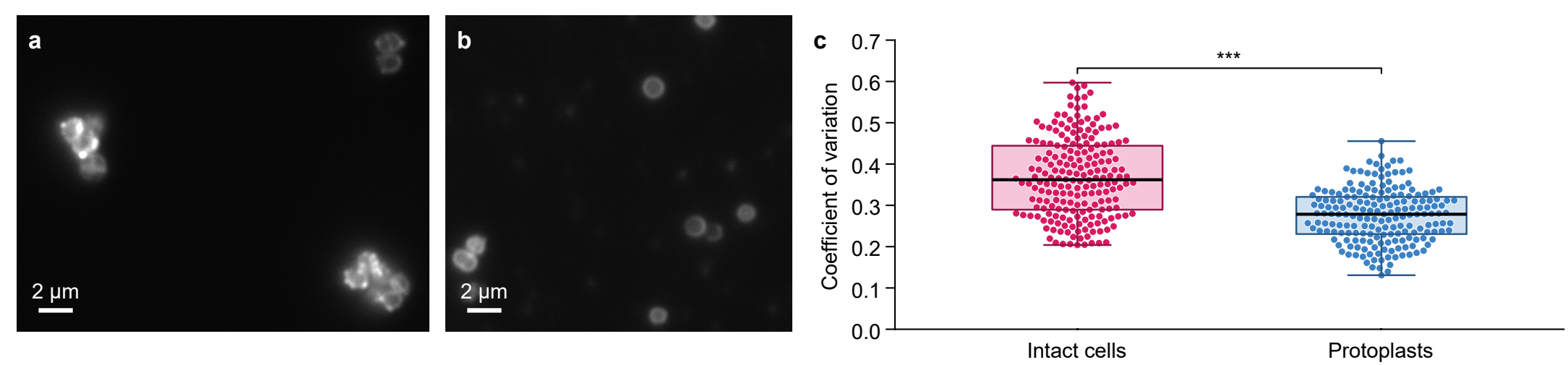
Cell wall removal reduces lateral membrane heterogeneity. Fluorescence Images of DiIC12(3) labeled *a* intact cells and *b* protoplasts. **c** Coefficient of variation (CV) of DiIC12(3) pixel intensity within each region of interest (ROI) for intact cells and protoplasts. Box plots show median (line), interquartile range (box), and individual data points where *n* = 202 for intact cells and *n* = 189 for protoplasts. Touching cells and clusters that could not be separated were measured as a single ROI. Statistical significance was assessed by Mann–Whitney *U* test (***p *<* 0.001).

### Cell wall removal slows small molecule transport

Having established that wall removal disrupts lateral membrane organization without altering bulk lipid order, we next tested whether this structural change affects passive small-molecule transport with time-resolved SHS (trSHS). The second harmonic fields generated by probe molecules in the two leaflets of a cell membrane are of opposite sign and interfere destructively. As such, the SHS intensity reports the asymmetry of the MG population across the bilayer rather than the total amount taken up. When examined over time, the SHS signal rises as molecules adsorb to the outer leaflet and decays as they populate the inner leaflet, making the decay a direct, real-time readout of the translocation step itself in living cells. Malachite green (MG) is a cationic quaternary ammonium compound (QAC) that partitions into and diffuses passively across lipid bilayers.[25, 55] MG generates a strong second harmonic signal upon adsorption to the membrane interface, making it a sensitive optical probe for monitoring passive transmembrane transport in real time using SHS.[25, 26, 56] Given that the cell wall would be the first cell component encountered by MG upon cell interaction, we start by looking for differences in early temporal behavior before examining longer transport dynamics.

Figure 4a shows the collected two-photon fluorescence (TPF) signal in green and orange arising from MG being introduced to samples containing protoplasts and intact cells, respectively, with the corresponding SHS signals shown in blue and pink. It is known that MG exhibits two-photon fluorescence in solution.[57, 58] The rise of this signal then reports on how quickly the added dye reaches the detection area of our apparatus and shows the time resolution of our measurement. The SHS signals of both intact cells and protoplasts rise on a similar timescale to each other and their respective TPF signals, so the loss of the cell wall reveals no difference in the MG shortest time dynamics that can be resolved by our instrument.

**Fig. 4.**
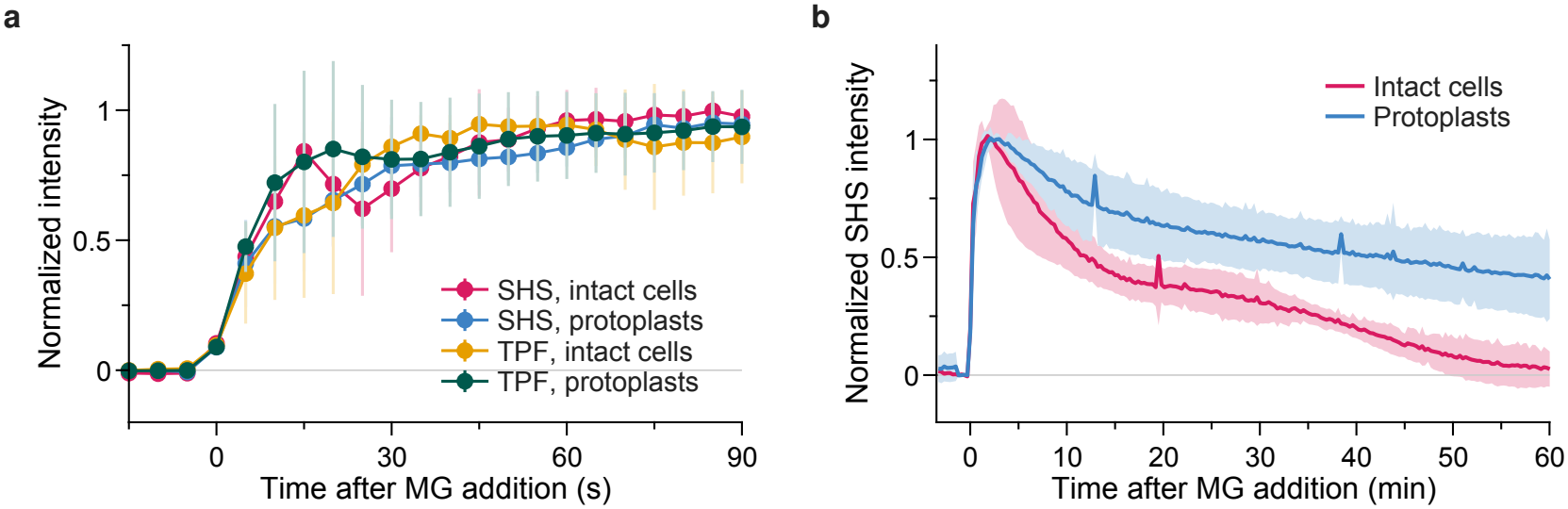
Malachite green (MG) transport across the membrane is slower after cell wall removal. **a** Normalized time-resolved second harmonic scattering (trSHS) and two-photon fluorescence (TPF) intensities during the first 90 s with each trace aligned to the time it reached 10% of its maximum (*t* = 0). **b** Normalized trSHS intensity over 60 min. after MG addition. Data are shown as mean ± s.d. (*n* = 3 biologically independent experiments per condition).

Moving to longer time SHS dynamics in Fig. 4b, we see that MG interacting with intact *S. aureus* cell (pink) yields a relatively rapid rise in the signal as the molecules adsorb to the outer leaflet and then a slower decay in the signal as the molecules cross the membrane. This dynamic behavior is consistent with observations of MG crossing model membrane systems[59] although the rate is approximately twice as slow for the living bacterial membrane. Significant contributors for this difference are efflux proteins which are examined in more detail below. SHS signal from MG transport through the protoplast membranes, as shown in blue in both Fig. 4a and b, does not match what would be expected if signals arose from a dye-wall interaction. First, within the time resolution of the measurement, the initial SHS rise is indistinguishable for intact cells and protoplasts (Fig. 4a). This suggests that MG associated with the cell wall does not contribute appreciably to the SHS signal, and that diffusion through the wall does not measurably slow MG’s arrival at the membrane. Second, the rate of MG transport through the membrane as indicated by the decay rate of the trSHS signal in Fig. 4b is observed to be slower when the cell wall is not present. This is opposite of what a simple diffusion-barrier model of the wall would predict.

### Cell wall removal does not alter malachite green binding

In principle, the slower transport observed in protoplasts could arise from a difference in how readily MG initially binds to the cell surfaces. To rule out this possibility, we characterized the initial interaction between MG and the cell surfaces of the intact bacteria vs. protoplasts using SHS binding assays. These experiments used the same setup as in Fig. 4 although the average SHS intensity over the first 60 seconds after MG introduction, when the signal is dominated by adsorption to the cell surface, was converted to the second harmonic electric field, which scales with the number of adsorbed, oriented MG molecules.[60, 61] When this signal is plotted as a function of MG concentration, a saturation occurs when binding sites are no longer available, and we report the MG concentration at half of the apparent maximum saturation. For a system at equilibrium, this value would be equal to the dissociation constant, *K_d_*, and we and others have previously reported it thus.[26–28, 44, 62–64] It is clear from Fig. 4, however, that the system is not at equilibrium as MG crosses the membrane, so here we maintain the [*c*]_1*/*2_ label for these quantities. From these measurements, we find no significant difference between the [*c*]_1*/*2_ values of protoplasts and intact cells. Removing the wall, therefore, did not measurably change the concentration dependence of initial MG adsorption, which argues against altered initial binding as the cause of the slower transport in protoplasts.

### MG transport differences persist when ATP-driven transport is inhibited

Understanding the source of the observed differences in trSHS dynamics requires knowledge about the mechanism of MG transport through the membrane, specifically whether it is protein- or lipid-mediated. As a QAC, there are known efflux pumps for MG in *S. aureus*.[65] Less is known, however, about the potential role of influx pumps on MG uptake. QACs have been shown previously to directly intercalate into and disrupt the cell membrane[66, 67], but previous SHS studies on *E. coli* have implicated a glucose transporter in facilitating MG transport.[68] As such the slower transport we observe in protoplasts could reflect a change in protein activity rather than the change in membrane domain structure shown in Fig. 3.

The potential role of proteins on the MG transport in our measurements can be assessed by removing energy sources from the cells. This is complicated for protoplasts as *S. aureus* can metabolize the sucrose used for osmotic stability. As an alternative, we treated cells with arsenate, which depletes cellular ATP and shuts down ATPase-dependent protein activity.[69, 70]

In Figure 6, the rate of translocation in both the intact and protoplast cells shows a faster decrease in signal relative to untreated cells (Fig. 4), indicating a loss of efflux protein activity.[71] Efflux activity was not apparent in our earlier SHS measurements of MG in *S. aureus*,[44, 71] and one possible explanation is the high sucrose concentration required for osmotic stability in these experiments, which provides a readily metabolized substrate capable of supporting pump activity.

Critically, the rate of dye transport still differs between intact cells and protoplasts, indicating that the observed differences in small-molecule dynamics do not depend on ATP-driven protein activity and instead depend on the structural changes to the lipid bilayer shown in Fig. 3.

## Discussion

The bacterial cell wall is conventionally understood as a passive mechanical shell that resists osmotic pressure and can slow the diffusion of molecules entering the cell. Our results show that the wall instead actively governs a biophysical property of the membrane itself: its lateral organization and thus its capacity to pass small molecules. Removing the wall does not open a faster route across the bilayer, as the classical barrier model would predict, but instead closes such a route by eliminating phase boundaries in the membrane that can facilitate small molecule uptake. This reframes the cell wall not merely as an outer boundary of the cell, but as a structural determinant of membrane function. As such the composition and integrity of the wall itself can act as a lever on how readily small molecules, including antibiotics, reach the cytoplasm.

Our data support a specific mechanistic chain. We observe, directly, that intact cells transport MG across the membrane faster than protoplasts (Fig. 4), that this difference is insensitive to ATP depletion (Fig. 6), and that it is not accompanied by any change in bulk lipid order, cardiolipin content (Fig. 2), or MG adsorption (Fig. 5). Independently, we observe that wall removal reduces the punctate heterogeneity of DiIC12 staining (Fig. 3). We cannot fully exclude that wall removal alters the surface charge or hydration landscape of the membrane independent of domain structure, which could also influence a cationic probe’s transit; however, the similar [*c*]_1*/*2_ values for MG adsorption on intact cells and protoplasts argue against a surface-charge-driven explanation (Fig. 5). Taken together, these observations implicate a model in which the wall confines the membrane into coexisting lipid domains, and the boundaries between those domains are the preferred sites of small-molecule crossing. While our measurements cannot directly localize the small molecule transport to a domain boundary, this explanation for our observations is supported by established biophysical simulations and experiments in multiple systems.[19–22]

**Fig. 5.**
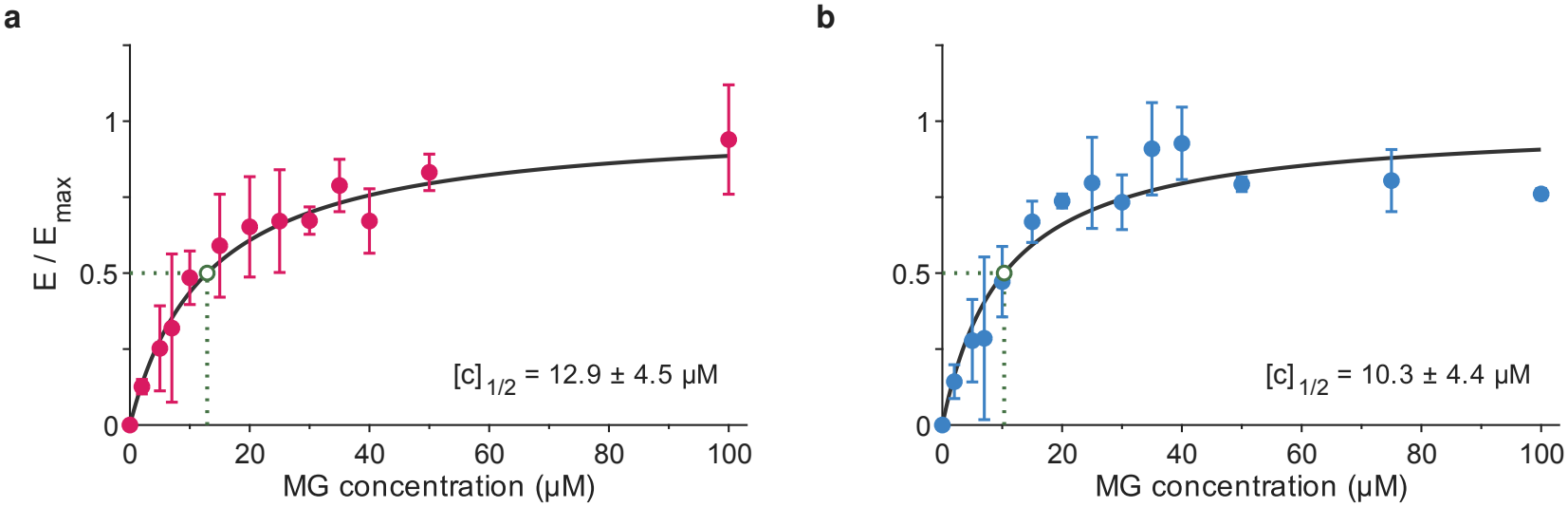
MG adsorption to the cell surface is not affected by cell wall removal. SHS binding assays showing the normalized second harmonic electric field, *E/E_max_*, as a function of MG concentration for **a** intact cells and **b** protoplasts. Black curves show the fitted function evaluated at the mean [*c*]_1*/*2_. Open circles and dotted lines mark the mean [*c*]_1*/*2_: 12.9 ± 4.5 *μ*M for intact cells and 10.3 ± 4.4 *μ*M for protoplasts (mean ± s.d., *n* = 3; Welch’s *t*-test, *p* = 0.52).

**Fig. 6.**
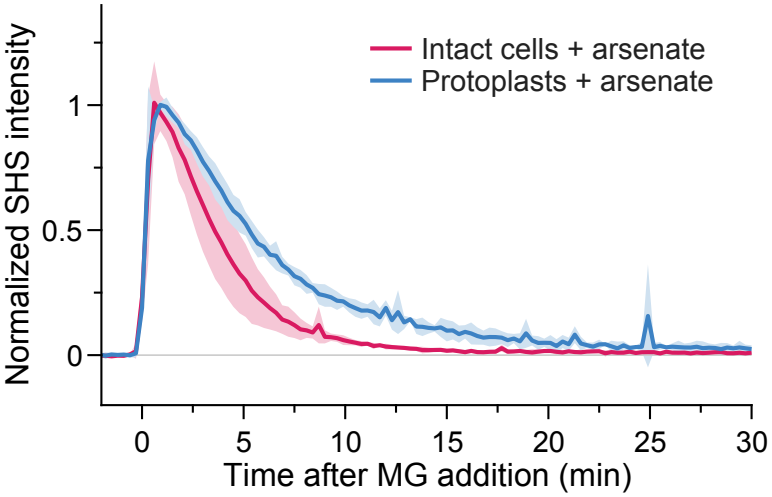
MG transport kinetics after disruption of ATP-driven protein function. Normalized trSHS intensity of intact cells and protoplasts incubated with 1.5 mM sodium arsenate for 15 min before MG addition. Data are shown as mean ± s.d. (*n* = 3 biologically independent experiments per condition).

This mechanism extends prior models of wall-membrane organization in bacteria but is not fully explained by the protein-mediated routes those models describe, though our data cannot rule such routes out entirely. In *Bacillus subtilis*, lateral membrane domains are maintained by the actin homolog MreB, and depolymerizing MreB produces a comparable collapse of fluid-domain heterogeneity.[15] As *S. aureus* lacks MreB, the results we present here cannot be explained by this cytoskeletal disruption model. An alternative candidate for the structural link between the wall and membrane could be the MreD-controlled protein scaffold that has previously been proposed in *S. aureus*.[72] While that work inferred wall confinement indirectly, our experiments provide a more direct empirical test of the same physical premise. Moreover, our results further expand the implications of this model to include a role in membrane transport. There may also be multiple, parallel structural interfaces involved in the observed wall-membrane coupling. Specifically, lipoteichoic acids are direct physical tethers between the wall and the membrane and have been shown to be capable of altering membrane organization in model systems.[73]

The extent to which this mechanism generalizes remains an open question. Because peptidoglycan is conserved across nearly all bacterial phyla, wall-dependent domain confinement is, in principle, a plausible general feature of walled bacteria rather than an idiosyncrasy of *S. aureus*. However, our data were collected in a single species, under osmotically protective *in vitro* conditions, using a single cationic probe molecule. Gram-negative organisms, which possess a thin wall sandwiched between two membranes, and Gram-positive species that retain MreB-based organization, may couple wall and membrane through different or additional mechanisms.

Gaining a deeper understanding of the interplay between the cell wall and membrane is essential in the continued development of antibiotics. It is well known that the mechanisms of multiple small molecule drugs, including *β*-lactams and daptomycin, act at the membrane–wall interface by disrupting cell wall synthesis machinery.[74–78] In addition, resistance mechanisms in bacteria have been linked to membrane domains.[6, 16, 79] These previous findings have been predominantly focused unidirectionally with initial alterations to the membrane weakening the wall. Our work adds an important dimension to this picture by showing how perturbations to the wall can impact the membrane and potentially make it less permeable. Directly tracking the resynthesis of the wall and its effect on membrane domain re-formation will be an important next step toward establishing the cell wall as a tunable target for modulating antibiotic entry.

## Methods

### Cellular Handling and Protoplast Generation

*S. aureus ATCC 27217* cells are streaked on Brain Heart Infusion(BHI; Millipore) agar plates and grown for 12-18 hours at 37°C. Single colonies are then inoculated into BHI Broth overnight. Cell cultures are set back to a growth phase of *OD*_600_=0.01 in BHI then grown to an OD_600_ ≈ 0.3. Both colony growth and setback cells are grown at 37°C aerobically.

Cells are then harvested and washed with phosphate-buffered saline (PBS) by centrifugation at 7000 rpm for 10 minutes. The cell wall is responsible for maintaining the osmotic gradient, and with its removal, the cells are susceptible to lysis. To circumvent lysis, the cells are resuspended in an isotonic TRIS (0.05 M; Sigma-Aldrich) solution utilizing 0.6 M sucrose (Sigma-Aldrich) and 0.145 M NaCl (Sigma-Aldrich). The protoplasts undergo an enzymatic cell wall digestion utilizing 75 *μ*g/ml lysostaphin (Sigma-Aldrich) and 25 *μ*g/ml DNase (Roche) for 1 hour under an ice bath.[41] Resultant protoplasts are centrifuged at 2970 rpm for 10 minutes and resuspended in an isosmotic media containing 0.6 M sucrose and 0.145 M NaCl. The resultant protoplast population is metabolically active and osmotically supported by the buffer solution.[37] Protoplast viability was confirmed by plating an aliquot on BHI agar and observing colony growth after 16 hours at 37°C.

### Transmission Electron Microscopy

Cell solutions were chemically fixed using 2.5%v/v glutaraldehyde for 1 hour at room temperature, then overnight at 4°C. The solutions were then placed on carbon supported mesh copper grids (Electron Microscopy Sciences), rinsed in sterile Milli-Q water, and negatively stained with Uranyless EM. Images were acquired using a JEOL JEM 1400-Flash TEM. Pixel sizes were 0.423 nm (intact cell) and 1.343 nm (protoplast). Envelope thickness was measured with custom MATLAB scripts. The cell boundary was traced automatically, and intensity profiles perpendicular to it were averaged over 40 nm lengths of the boundary. For intact cells, wall thickness was taken as the distance between the steepest intensity rises at the plasma membrane and at the outer wall edge. For protoplasts, the boundary thickness was taken as the full width at half maximum of a Gaussian fit to the dark boundary line. Thickness was measured at 11 (intact cell) and 10 (protoplast) positions along the boundary of one cell of each type and is reported as mean ± s.d. (intact cell wall 25.7 ± 2.1 nm; protoplast boundary 8.4 ± 0.4 nm).

### Brightfield Microscopy

Gram’s staining was performed after ethanol-fixing the cells on a glass coverslip for 15 minutes. To stain, the slides were flooded with crystal violet (60 seconds), Gram’s Iodine (60 seconds), decolorizer (15 seconds), and safranin (60 seconds).[38]

Slides were rinsed with DI water between each step. Imaging was performed on an inverted Ti-Eclipse Nikon microscope equipped with a 60x 1.4 NA objective and a Thorlabs CMOS color camera (CS165CU1).

### Steady State Fluorescence

The cardiolipin assay was performed using the Cardiolipin Assay Kit (Abcam; ab241036) following the manufacturer’s protocol. Fluorescence was collected using a Spectramax iD3 plate reader with an excitation/emission of 340/480 nm. Sample fluorescence was normalized to the corresponding blank and is reported in arbitrary units. *S. aureus* grows in clusters and protoplasts are osmotically fragile, so cell numbers could not be counted reliably. Values are therefore reported per equal sample volume and are used only to compare intact cells with protoplasts prepared from the same culture.

For laurdan and DPH measurements, cells and protoplasts were suspended in isotonic PBS (0.145 M NaCl, 0.6 M sucrose) after removal from the ice bath. Samples were incubated with 5 *μ*M laurdan (TOCRIS) for 30 minutes at 37°C in the dark,[44] and emission spectra were measured from 400-530 nm with excitation at 350 nm. GP values were calculated using:

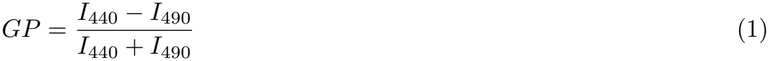

where *I*_440_ and *I*_490_ are the intensities of the fluorescence emission at 440 nm and 490 nm. DPH (Thermo Fisher) samples were prepared identically, except that 10 *μ*M DPH was incubated for 45 min,[44] and anisotropy was measured at 430 nm emission with excitation at 350 nm. For these measurements fluorescence spectra were collected on a Horiba FluoroMax Plus. For all three assays, biological triplicates for each condition were compared using a two-sided Welch’s *t*-test computed with custom MATLAB scripts.

### Time-resolved Second Harmonic scattering

A Mai Tai Ti:sapphire oscillator (Spectra-Physics; ∼100 fs pulses, 100 mW) was focused inside a 2 mm quartz flow cell (Starna). Scattered light was filtered with 400/10 nm and 695/40 nm bandpass filters to collect SHS and two-photon fluorescence (TPF), respectively, which were detected simultaneously with photomultiplier tubes (Hamamatsu) and recorded every 0.25 s. Before use, flow cells were passivated against cell adhesion by coating with 50 *μ*M filtered bovine serum albumin (BSA; Fisher Bio) for 10 min, rinsing with Tris buffer and cross-linking with 1% glutaraldehyde (Fisher Scientific), as previously described.[28]

Cell solutions were prepared as described above, then resuspended in BHI broth supplemented with 0.145 M NaCl and 0.6 M sucrose. During analysis, cells were continuously flowed, and 0.2 % EC-oxyrase was added to reduce photodamage. 2.5 mM MG stock solution was prepared using pH 4 sterile Milli-Q water, then vortexed to dissolve. The final concentration of MG in the cell solution was 25 *μ*M. MG was added after ∼3.5 min of baseline recording, and the signal was recorded for ∼60 min (Fig. 4) or 45 min (Fig. 6). Data were acquired with in-house LabVIEW software and analysed with custom MATLAB scripts. Each trace was baseline-subtracted, averaged into 5 s (Fig. 4a) or 18 s (Figs. 4b and 6) bins, normalized to its maximum and aligned at the time it reached 10% of that maximum (*t* = 0). Data are shown as mean ± s.d. of independent experiments.

For ATP depletion experiments, intact cells and protoplasts were incubated with 1.5 mM sodium arsenate for 15 min before MG addition,[70] and trSHS measurements were performed as described above.

### Second Harmonic Binding Assay

Using the instrument described above, SHS binding assays were conducted across 13 separate 1 mL aliquots of cell suspension. Immediately before measurement, 10 *μ*L of MG at increasing stock concentrations was added to each aliquot then placed in the sampling position. The SHS intensity (*I*) was averaged over the first 60 s after addition and the flow cell was flushed between each measurement. The second harmonic electric field was calculated as 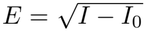, where *I*_0_ is the intensity of the same suspension before MG addition. Because *E* scales with the number of adsorbed, oriented MG molecules,[60, 61] each experiment (*n* = 3 independent cultures per condition) was fit separately in MATLAB by least squares with the Langmuir-type saturation function

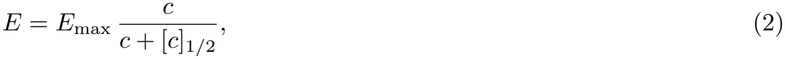

where *c* is the MG concentration, *E*_max_ the saturating field, and [*c*]_1*/*2_ the concentration at which *E* reaches half of *E*_max_.[59] Because MG is transported across the membrane during the measurement, the system is not at adsorption equilibrium, and [*c*]_1*/*2_ is reported as an apparent half-saturation concentration rather than a dissociation constant. [*c*]_1*/*2_ values are given as mean ± s.d. of the three experiments and were compared between intact cells and protoplasts by two-sided Welch’s *t*-test.

### Fluorescence Microscopy

To obtain DiIC12(3) (Corning) labeled cells, an overnight culture of cells was set back to OD_600_=0.01 in fresh BHI broth supplemented with 5 *μ*g/mL DiIC12. After 2.5 hours of growth to approximately OD_600_=0.3, cells were harvested, washed with PBS, underwent cell wall digestion as described above for protoplasts or control treated for intact cells, then washed and resuspended in isotonic PBS. Cells were then immobilized on plasma-cleaned coverglass. The fluorescence images were collected with ANDOR Zyla sCMOS camera using a Nikon Eclipse Ti-2 inverted microscope with a 1.45 NA 100× Plan Apo objective. Excitation was 525/50 nm and emission was collected at 600/25 nm. Images were collected from 3 biologically independent cultures. To quantify heterogeneity in pixel intensity, regions of interest (ROIs) were outlined around individual cells in ImageJ after background subtraction using thresholding, with touching cells treated as a single ROI. ROIs corresponding to cell-wall fragments, debris or out-of-focus objects were removed by visual inspection, leaving 202 intact-cell and 189 protoplast ROIs from 12 and 8 images, respectively. The mean pixel intensity and standard deviation within each ROI were measured using ImageJ, and the coefficient of variation (CV) was calculated and plotted by dividing the standard deviation by the mean [52] using MATLAB. CV values of intact cells and protoplasts were compared with a two-sided *Mann–Whitney U* test.[53, 54]

## Acknowledgments

The author(s) would like to acknowledge the University of Tennessee “Advanced Microscopy and Imaging Center – RRID:SCR_028273” for the use of the JEOL JEM 1400-Flash TEM and for scientific and technical assistance. Additionally, we thank the Bioanalytical Resource Facility (BRF) in the Department of Biochemistry & Cellular and Molecular Biology at the University of Tennessee, Knoxville, for access to instrumentation and technical support with the Molecular Devices SpectraMax iD3.

## Declarations

### Consent for publication

All authors consent to the publication of these materials.

### Data availability

The datasets generated during and/or analysed during the current study are available from the corresponding author on reasonable request.

### Materials availability

Correspondence and requests for materials should be addressed to T.R.C.

### Author contribution

K.L.P. and T.R.C. worked to design the research. K.L.P. performed the experimental analyses for Gram staining, TEM, time-resolved second harmonic scattering experiments, and binding assays. S.B. performed epifluorescence imaging of the DiIC12(3) samples and developed the image-analysis workflow for CV calculations. V.L. performed laurdan and DPH studies, and A.L.W. performed the CL assay experiments. K.L.P., T.R.C., and S.B. contributed to manuscript writing, and all authors provided revisions.

## References

[1] Singer, S. J. & Nicolson, G. L. The fluid mosaic model of the structure of cell membranes. Science 175, 720–731 (1972).

[2] Nicolson, G. L. The fluid–mosaic model of membrane structure: Still relevant to understanding the structure, function and dynamics of biological membranes after more than 40 years. Biochimica et Biophysica Acta (BBA) - Biomembranes 1838, 1451–1466 (2014).

[3] Lingwood, D. & Simons, K. Lipid rafts as a membrane-organizing principle. Science 327, 46–50 (2010).

[4] Sezgin, E., Levental, I., Mayor, S. & Eggeling, C. The mystery of membrane organization: composition, regulation and roles of lipid rafts. Nature Reviews Molecular Cell Biology 18, 361–374 (2017).

[5] Matsumoto, K., Kusaka, J., Nishibori, A. & Hara, H. Lipid domains in bacterial membranes. Molecular Microbiology 61, 1110–1117 (2006).

[6] García-Fernández, E. et al. Membrane microdomain disassembly inhibits MRSA antibiotic resistance. Cell 171, 1354–1367.e20 (2017).

[7] Koch, G. et al. Attenuating staphylococcus aureus virulence by targeting flotillin protein scaffold activity. Cell Chemical Biology 24, 845–857.e6 (2017).

[8] Mielich-Süss, B. et al. Flotillin scaffold activity contributes to type VII secretion system assembly in staphylococcus aureus. PLOS Pathogens 13, e1006728 (2017).

[9] Strahl, H. & Errington, J. Bacterial membranes: Structure, domains, and function. Annual Review of Microbiology 71, 519–538 (2017).

[10] Epand, R. M. & Epand, R. F. Domains in bacterial membranes and the action of antimicrobial agents. Molecular BioSystems 5, 580–587 (2009).

[11] Bramkamp, M. & Lopez, D. Exploring the existence of lipid rafts in bacteria. Microbiology and Molecular Biology Reviews 79, 81–100 (2015).

[12] Lopez, D. & Koch, G. Exploring functional membrane microdomains in bacteria: an overview. Current Opinion in Microbiology 36, 76–84 (2017).

[13] Mileykovskaya, E. & Dowhan, W. Cardiolipin membrane domains in prokaryotes and eukaryotes. Biochimica et Biophysica Acta (BBA) - Biomembranes 1788, 2084–2091 (2009).

[14] García-Heredia, A. Plasma membrane-cell wall feedback in bacteria. Journal of Bacteriology 205, e00433–22 (2023).

[15] Strahl, H., Bürmann, F. & Hamoen, L. W. The actin homologue MreB organizes the bacterial cell membrane. Nature Communications 5, 3442 (2014).

[16] Müller, A. et al. Daptomycin inhibits cell envelope synthesis by interfering with fluid membrane microdomains. Proceedings of the National Academy of Sciences of the United States of America 113, E7077–E7086 (2016).

[17] Melcrová, A. et al. Lateral membrane organization as target of an antimicrobial peptidomimetic compound. Nature Communications 14, 4038 (2023).

[18] Zheng, X. et al. The cell envelope of staphylococcus aureus selectively controls the sorting of virulence factors. Nature Communications 12, 6193 (2021).

[19] Papahadjopoulos, D., Jacobson, K., Nir, S. & Isac, I. Phase transitions in phospholipid vesicles fluorescence polarization and permeability measurements concerning the effect of temperature and cholesterol. Biochimica et Biophysica Acta (BBA) - Biomembranes 311, 330–348 (1973).

[20] Ghysels, A. et al. Permeability of membranes in the liquid ordered and liquid disordered phases. Nature Communications 10, 5616 (2019).

[21] Yang, L. & Kindt, J. T. Simulation study of the permeability of a model lipid membrane at the fluid–solid phase transition. Langmuir 31, 2187–2195 (2015).

[22] Yang, L. & Kindt, J. T. Line tension assists membrane permeation at the transition temperature in mixed-phase lipid bilayers. The Journal of Physical Chemistry B 120, 11740–11750 (2016).

[23] Cama, J., Henney, A. M. & Winterhalter, M. Breaching the barrier: Quantifying antibiotic permeability across Gram-negative bacterial membranes. Journal of Molecular Biology 431, 3531–3546 (2019).

[24] Frallicciardi, J., Gabba, M. & Poolman, B. Determining small-molecule permeation through lipid membranes. Nature Protocols 17, 2620–2646 (2022).

[25] Srivastava, A. & Eisenthal, K. B. Kinetics of molecular transport across a liposome bilayer. Chemical Physics Letters 292, 345–351 (1998).

[26] Zeng, J., Eckenrode, H. M., Dounce, S. M. & Dai, H.-L. Time-resolved molecular transport across living cell membranes. Biophysical Journal 104, 139–145 (2013).

[27] Miller, L. N., Brewer, W. T., Williams, J. D., Fozo, E. M. & Calhoun, T. R. Second harmonic generation spectroscopy of membrane probe dynamics in Gram-positive bacteria. Biophysical Journal 117, 1419–1428 (2019).

[28] Miller, L. N., Blake, M. J., Page, E. F., Castillo, H. B. & Calhoun, T. R. Phosphate ions alter the binding of daptomycin to living bacterial cell surfaces. ACS Infectious Diseases 7, 3088–3095 (2021).

[29] Blake, M. J., Castillo, H. B., Curtis, A. E. & Calhoun, T. R. Facilitating flip-flop: Structural tuning of molecule-membrane interactions in living bacteria. Biophysical Journal 122, 1735–1747 (2023).

[30] Wilhelm, M. J., Sharifian Gh., M. & Dai, H.-L. Chemically induced changes to membrane permeability in living cells probed with nonlinear light scattering. Biochemistry 54, 4427–4430 (2015).

[31] Kumar, D., Gayen, A. & Chandra, M. Hypo-osmotic stress increases permeability of individual barriers in escherichia coli cell envelope, enabling rapid drug transport. ACS Infectious Diseases 9, 2471–2481 (2023).

[32] Nikolic, P. & Mudgil, P. The cell wall, cell membrane and virulence factors of staphylococcus aureus and their role in antibiotic resistance. Microorganisms 11, 259 (2023).

[33] Francius, G., Domenech, O., Mingeot-Leclercq, M. P. & Dufrêne, Y. F. Direct observation of staphylococcus aureus cell wall digestion by lysostaphin. Journal of Bacteriology 190, 7904–7909 (2008).

[34] Pasquina-Lemonche, L. et al. The architecture of the Gram-positive bacterial cell wall. Nature 582, 294–297 (2020).

[35] Weidenmaier, C. & Peschel, A. Teichoic acids and related cell-wall glycopolymers in Gram-positive physiology and host interactions. Nature Reviews Microbiology 6, 276–287 (2008).

[36] Brown, S., Santa Maria, J. P. & Walker, S. Wall teichoic acids of Gram-positive bacteria. Annual Review of Microbiology 67, 313–336 (2013).

[37] Coles, N. W. & Gross, R. Preparation of metabolically active staphylococcus aureus protoplasts by use of the aeromonas hydrophila lytic enzyme. Journal of Bacteriology 115, 746–751 (1973).

[38] Tripathi, N. & Sapra, A. Gram staining. StatPearls (StatPearls Publishing, Treasure Island, FL) (2023). URL https://www.ncbi.nlm.nih.gov/books/NBK562156/.

[39] Matias, V. R. F. & Beveridge, T. J. Native cell wall organization shown by cryo-electron microscopy confirms the existence of a periplasmic space in staphylococcus aureus. Journal of Bacteriology 188, 1011–1021 (2006).

[40] Xiong, Y. Q., Mukhopadhyay, K., Yeaman, M. R., Adler-Moore, J. & Bayer, A. S. Functional interrelationships between cell membrane and cell wall in antimicrobial peptide-mediated killing of staphylococcus aureus. Antimicrobial Agents and Chemotherapy 49, 3114–3121 (2005).

[41] Kim, S. J., Singh, M. & Schaefer, J. Oritavancin binds to isolated protoplast membranes but not intact protoplasts of staphylococcus aureus. Journal of Molecular Biology 391, 414–425 (2009).

[42] Jay, A. G. & Hamilton, J. A. Disorder amidst membrane order: Standardizing laurdan generalized polarization and membrane fluidity terms. Journal of Fluorescence 27, 243–249 (2017).

[43] Vanounou, S., Pines, D., Pines, E., Parola, A. H. & Fishov, I. Coexistence of domains with distinct order and polarity in fluid bacterial membranes. Photochemistry and Photobiology 76, 1–11 (2002).

[44] Blake, M. J., Page, E. F., Smith, M. E. & Calhoun, T. R. Miltefosine impacts small molecule transport in Gram-positive bacteria. RSC Chemical Biology 5, 981–988 (2024).

[45] Lakowicz, J. R., Prendergast, F. G. & Hogen, D. Differential polarized phase fluorometric investigations of diphenylhexatriene in lipid bilayers. quantitation of hindered depolarizing rotations. Biochemistry 18, 508–519 (1979).

[46] Mykytczuk, N. C. S., Trevors, J. T., Leduc, L. G. & Ferroni, G. D. Fluorescence polarization in studies of bacterial cytoplasmic membrane fluidity under environmental stress. Progress in Biophysics and Molecular Biology 95, 60–82 (2007).

[47] Brewer, W., Harrison, J., Saito, H. E. & Fozo, E. M. Induction of daptomycin tolerance in enterococcus faecalis by fatty acid combinations. Applied and Environmental Microbiology 86, e01178–20 (2020).

[48] Roy, A., Dutta, R., Kundu, N., Banik, D. & Sarkar, N. A comparative study of the influence of sugars sucrose, trehalose, and maltose on the hydration and diffusion of DMPC lipid bilayer at complete hydration: Investigation of structural and spectroscopic aspect of lipid–sugar interaction. Langmuir 32, 5124–5134 (2016).

[49] López, C. S., Garda, H. A. & Rivas, E. A. The effect of osmotic stress on the biophysical behavior of the bacillus subtilis membrane studied by dynamic and steady-state fluorescence anisotropy. Archives of Biochemistry and Biophysics 408, 220–228 (2002).

[50] Wenzel, M., Vischer, N. O. E., Strahl, H. & Hamoen, L. W. Assessing membrane fluidity and visualizing fluid membrane domains in bacteria using fluorescent membrane dyes. Bio-protocol 8, e3063 (2018).

[51] Blachutzik, J. O., Demir, F., Kreuzer, I., Hedrich, R. & Harms, G. S. Methods of staining and visualization of sphingolipid enriched and non-enriched plasma membrane regions of arabidopsis thaliana with fluorescent dyes and lipid analogues. Plant Methods 8, 28– (2012).

[52] Wheatley, B. A. et al. Nanotopography modulates cytoskeletal organization and dynamics during T cell activation. Molecular Biology of the Cell 33, ar92 (2022).

[53] Dehaene, H., De Neve, J. & Rosseel, Y. A Wilcoxon–Mann–Whitney test for latent variables. Frontiers in Psychology 12, 754898 (2021).

[54] Mann, H. B. & Whitney, D. R. On a test of whether one of two random variables is stochastically larger than the other. The Annals of Mathematical Statistics 18, 50–60 (1947).

[55] Hu, X. H. & Dai, H. L. Effect of molecular structure on membrane diffusion: Triphenylmethanes across escherichia coli studied by second harmonic light scattering. The Journal of Chemical Physics 161, 124701 (2024).

[56] Page, E. F., Blake, M. J., Foley, G. A. & Calhoun, T. R. Monitoring membranes: The exploration of biological bilayers with second harmonic generation. Chemical Physics Reviews 3, 041307 (2022).

[57] Wang, H., Yan, E. C. Y., Borguet, E. & Eisenthal, K. B. Second harmonic generation from the surface of centrosymmetric particles in bulk solution. Chemical Physics Letters 259, 15–20 (1996).

[58] Haber, L. H., Kwok, S. J. J., Semeraro, M. & Eisenthal, K. B. Probing the colloidal gold nanoparticle/aqueous interface with second harmonic generation. Chemical Physics Letters 507, 11–14 (2011).

[59] Liu, Y., Yan, E. C. Y. & Eisenthal, K. B. Effects of bilayer surface charge density on molecular adsorption and transport across liposome bilayers. Biophysical Journal 80, 1004–1012 (2001).

[60] Eisenthal, K. B. Second harmonic spectroscopy of aqueous nano- and microparticle interfaces. Chemical Reviews 106, 1462–1477 (2006).

[61] Wang, H., Yan, E. C. Y., Liu, Y. & Eisenthal, K. B. Energetics and population of molecules at microscopic liquid and solid surfaces. The Journal of Physical Chemistry B 102, 4446–4450 (1998).

[62] Dikkumbura, A. S. et al. Influence of acetaminophen on molecular adsorption and transport properties at colloidal liposome surfaces studied by second harmonic generation spectroscopy. Langmuir 38, 3852–3859 (2022).

[63] Hamal, P. et al. Molecular adsorption and transport at liposome surfaces studied by molecular dynamics simulations and second harmonic generation spectroscopy. The Journal of Physical Chemistry B 123, 7722–7730 (2019).

[64] Sharifian Gh., M., Wilhelm, M. J. & Dai, H.-L. Label-free optical method for quantifying molecular transport across cellular membranes in vitro. The Journal of Physical Chemistry Letters 7, 3406–3411 (2016).

[65] Wassenaar, T. M., Ussery, D., Nielsen, L. N. & Ingmer, H. Review and phylogenetic analysis of qac genes that reduce susceptibility to quaternary ammonium compounds in staphylococcus species. European Journal of Microbiology and Immunology 5, 44–61 (2015).

[66] Jennings, M. C., Minbiole, K. P. C. & Wuest, W. M. Quaternary ammonium compounds: An antimicrobial mainstay and platform for innovation to address bacterial resistance. ACS Infectious Diseases 1, 288–303 (2015).

[67] Ioannou, C. J., Hanlon, G. W. & Denyer, S. P. Action of disinfectant quaternary ammonium compounds against staphylococcus aureus. Antimicrobial Agents and Chemotherapy 51, 296–306 (2007).

[68] Hu, X.-H. et al. Effect of exogenous glucose on molecular transport through bacterial membranes studied by second harmonic light scattering. The Journal of Physical Chemistry B 128, 12379–12388 (2024).

[69] Conlon, B. P. et al. Persister formation in staphylococcus aureus is associated with ATP depletion. Nature Microbiology 1, 16051 (2016).

[70] Baek, S. et al. Heavy metals promote the formation of multidrug-tolerant staphylococcus aureus and escherichia coli persisters. Ecotoxicology and Environmental Safety 293, 118014 (2025).

[71] Page, E. F., Blackmon, M. F. & Calhoun, T. R. Second harmonic scattering investigation of bacterial efflux induced by the antibiotic tetracycline. The Journal of Chemical Physics 161, 174710 (2024).

[72] García-Lara, J. et al. Supramolecular structure in the membrane of staphylococcus aureus. Proceedings of the National Academy of Sciences of the United States of America 112, 15725–15730 (2015).

[73] Bharatiya, B. et al. Mixed liposomes containing Gram-positive bacteria lipids: Lipoteichoic acid (LTA) induced structural changes. Colloids and Surfaces B: Biointerfaces 199, 111551 (2021).

[74] Tipper, D. J. & Strominger, J. L. Mechanism of action of penicillins: a proposal based on their structural similarity to acyl-D-alanyl-D-alanine. Proceedings of the National Academy of Sciences of the United States of America 54, 1133–1141 (1965).

[75] Cho, H., Uehara, T. & Bernhardt, T. G. Beta-lactam antibiotics induce a lethal malfunctioning of the bacterial cell wall synthesis machinery. Cell 159, 1300–1311 (2014).

[76] Buttress, J. A. et al. The last resort antibiotic daptomycin exhibits two independent antibacterial mechanisms of action. Nature Communications 16, 10320– (2025).

[77] Grein, F. et al. Ca^2+^-daptomycin targets cell wall biosynthesis by forming a tripartite complex with undecaprenyl-coupled intermediates and membrane lipids. Nature Communications 11, 1455– (2020).

[78] Rimal, B. et al. The effects of daptomycin on cell wall biosynthesis in enterococcal faecalis. Scientific Reports 13, 12227 (2023).

[79] Hui, J. et al. Photo-disassembly of membrane microdomains revives conventional antibiotics against MRSA. Advanced Science 7, 1903117 (2020).

